# Beta-frequency subthalamic deep brain stimulation enhances cortical beta oscillations, slows responses and improves response control

**DOI:** 10.64898/2026.12.08.772193

**Authors:** Lucy M. Werner, Fabrice Hubschmid, Holger Krause, Alfons Schnitzler, Jan Hirschmann

**Affiliations:** Institute of Clinical Neuroscience and Medical Psychology, Medical Faculty and University Hospital Düsseldorf, Heinrich Heine University Düsseldorf, 40225 Germany; Center for Movement Disorders and Neuromodulation, Department of Neurology, Medical Faculty and University Hospital Düsseldorf, Heinrich Heine University Düsseldorf, 40225 Germany

## Abstract

Beta-band activity has been implicated in response inhibition and, more generally, in functional inhibition, extending beyond motor control. The evidence is mostly correlative so far. Whether experimentally increasing beta activity enhances response inhibition remains unclear.

Here, we tested this by applying beta-frequency (30 Hz) subthalamic nucleus deep brain stimulation (DBS) in 20 people with Parkinson’s disease while they performed a cued Go/NoGo task during magnetoencephalography scans. Behavioral and electrophysiological measures were compared to DBS OFF.

Misleading cues prolonged reaction times and increased commission errors, confirming increased response conflict. Beta DBS also prolonged reaction times reduced error rates in incongruent Go and NoGo trials, but not in congruent trials. At the electrophysiological level, beta DBS increased pre-movement beta power in left dorsal premotor cortex, and higher levels of beta power were associated with longer reaction times.

These observations demonstrate that stimulation in the beta band causes slower reactions and improves performance, particularly when cues are misleading, consistent with reduced cue reliance. They point to complex interactions between motor and cognitive effects rather than domain-general functional inhibition.

**Significance Statement:** Beta oscillations have been linked to both motor slowing and response inhibition, suggesting that beta activity acts as a neural brake on behavior. Here, we tested this by applying 30 Hz subthalamic nucleus deep brain stimulation in people with Parkinson’s disease. Stimulation boosted beta activity in the cortex and slowed down responses. Rather than improving only response inhibition, it improved performance in all trials that contained a misleading cue. This suggests that beta stimulation might have participants to stay focused on the target.

## Introduction

Beta oscillations (13-35 Hz) in sensorimotor cortices and basal ganglia are closely linked to motor control. They are believed to play a key role in regulating motor output (Barone & Rossiter, 2021), favoring maintenance of the current sensorimotor state (“status quo“) and exerting an inhibitory influence on motor processing (Engel & Fries, 2010; Zhang, Chen, et al., 2008).

Beyond its role in motor control, beta activity has been shown to be involved in higher-order cognitive control processes, including inhibitory control, defined as the ability to suppress responses and guide behavior in a goal-directed manner (Diamond, 2013). Inhibitory control has been proposed to constitute a domain-general process regulating both motor and non-motor representations, potentially supported by a common fronto-subthalamic mechanism operating in the beta band (Wessel & Anderson, 2023). One specific aspect of inhibitory control is response inhibition, which is commonly assessed using Go/NoGo tasks, in which participants are required to execute a response to frequent Go stimuli while withholding responses to infrequent NoGo stimuli (Diamond, 2013). Failures to withhold responses in NoGo trials (commission errors) provide a behavioral index of response inhibition performance (Wright et al., 2014). Within this framework, beta oscillations have been shown to differentiate between movement execution and response inhibition. In Go/NoGo tasks, stronger beta desynchronization is typically observed in Go trials, whereas beta activity is relatively preserved or increased during successful inhibition in NoGo trials, particularly over frontal and sensorimotor regions (Alegre, Gurtubay, et al., 2004; Swann et al., 2009). Together, these findings support a functional involvement of beta oscillations in response inhibition. Response inhibition can involve both proactive and reactive mechanisms, reflecting goal-driven preparation to stop responses (proactive) and rapid stopping of responses triggered by external signals (reactive) (Aron, 2011).

Response inhibition is thought to be mediated by a fronto–basal ganglia network, in which prefrontal regions, particularly the right inferior frontal cortex and the presupplementary motor area, generate a stop command that is transmitted via the basal ganglia to interrupt the ongoing Go process (Aron, 2011; Aron et al., 2016). Within this network, the hyperdirect pathway linking frontal cortical regions to the STN is thought to provide a particularly rapid route (Aron et al., 2007; Aron et al., 2016; Chen et al., 2020; Nambu et al., 2002). The STN has therefore been proposed to act as a brake on responses (Cavanagh et al., 2011; Frank et al., 2007). In line with this view, beta activity within the STN has been linked to the successful inhibition of motor responses (Diesburg et al., 2021; Ray et al., 2012). More recent evidence indicates that fronto-subthalamic beta activity is dynamically engaged and released depending on the specific inhibitory demands of the behavioral context (Soh et al., 2026), further supporting a mechanistic contribution of subthalamic beta oscillations to response inhibition.

Dysregulation of this network occurs in Parkinson’s disease (PD), a neurodegenerative disorder characterized by motor symptoms such as bradykinesia, akinesia, tremor, and rigidity (Moustafa et al., 2016). Electrophysiological recordings consistently reveal pathologically enhanced beta-band activity (13–35 Hz) within the STN and other basal ganglia structures (Kuhn et al., 2006; Neumann et al., 2016). This elevated beta activity has been closely linked to motor impairment in PD (Neumann et al., 2016; van Wijk et al., 2016). In particular, low-beta oscillations have been proposed to exert an “antikinetic” influence on the motor system (Brown, 2003; Chandrasekaran et al., 2019). High frequency (∼130 Hz) deep brain stimulation (DBS) of the STN is widely used to alleviate motor symptoms in PD and has been shown to suppress beta oscillations in both the STN (Eusebio et al., 2011; Kühn et al., 2008) and cortical regions (Abbasi et al., 2018; Muthuraman et al., 2021). Importantly, the extent of beta suppression has been linked to the degree of motor improvement (Feldmann et al., 2022; Oswal et al., 2016). In contrast, brain stimulation at beta frequencies has been shown to increase cortical beta activity (Werner et al., 2025) and to slow movement (Chen et al., 2007; Eusebio et al., 2008; Fogelson et al., 2005; Joundi et al., 2012; Pogosyan et al., 2009; Werner et al., 2025), suggesting a causal role of beta oscillations in motor control. Yet evidence for such causal effects is largely restricted to basic motor behavior, and it remains unclear whether similar mechanisms extend to cognitive control processes, such as response inhibition.

Here, we investigated how experimentally enhancing beta activity via unilateral 30 Hz STN stimulation modulates motor execution and response inhibition. Patients performed a cued Go/NoGo task during beta-band DBS (30Hz stimulation) and DBS OFF conditions in which preparatory cues signaled the upcoming response instruction (Go or NoGo). Some of the cues were misleading, such that participants had to withhold already prepared movements or needed to initiate movements unexpectedly. This design allowed us to probe within-trial beta dynamics related to the formation and violation of expectations. Cortical oscillatory activity was assessed using magnetoencephalography (MEG), and in a subset of patients, subthalamic local field potentials (LFPs) were recorded in the DBS OFF condition.

We hypothesized that beta power would be differentially modulated during movement execution and inhibition, showing stronger desynchronization in Go compared to NoGo trials. Furthermore, we expected beta activity to reflect proactive and reactive control processes, with cue- and target-related modulations depending on trial type. Finally, we hypothesized that experimentally enhancing beta activity via beta DBS would prolong reaction times and reduce commission errors compared to DBS OFF.

## Materials and Methods

### Patients

This study initially included 24 patients with idiopathic PD, recruited at the Center for Movement Disorders and Neuromodulation, University Hospital Düsseldorf, during routine inpatient or outpatient visits. Four patients were excluded due to poor data quality or early termination of the experiment due to fatigue, leaving a final sample of 20 patients (12 males, mean age 63.55 ± 7.48 years). All patients were implanted with a STN DBS system. Electrode localization using Lead-DBS v3.2.1 (Horn and Kühn, 2015; see section Electrode Localization) confirmed correct electrode placement in all included patients (see Fig 1.)

**Figure 1.**
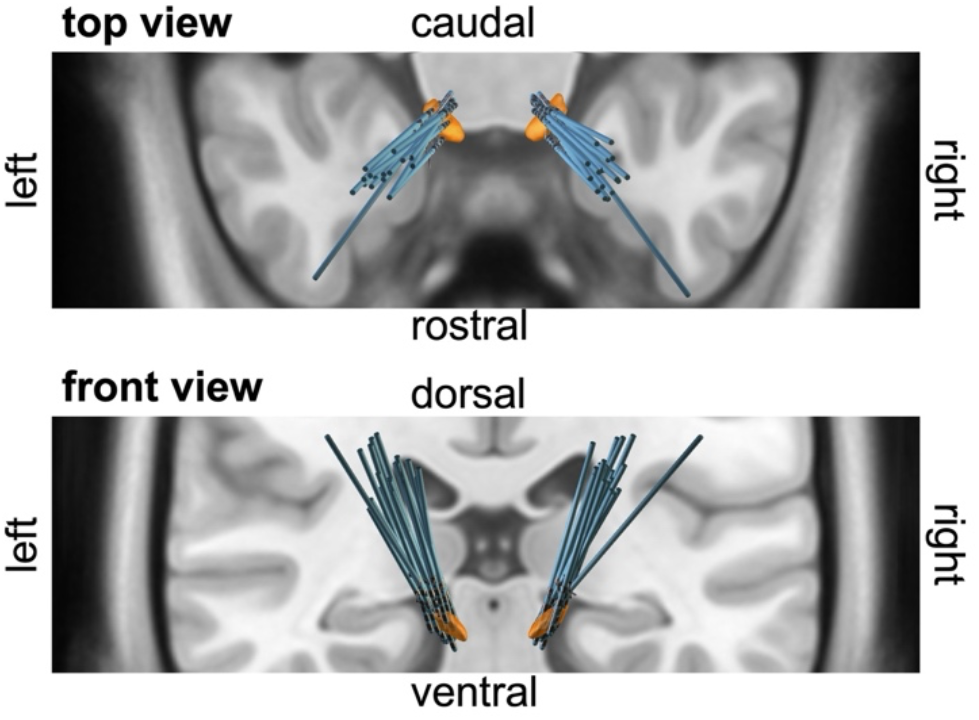
Reconstruction of electrode locations. Electrode locations are visualized in ICBM 2009b nonlinear asymmetric MNI space (Fonov et al., 2011). The subthalamic nucleus, shown in orange, is defined according to the DISTAL atlas (Ewert et al., 2018).

The medication schedule remained unchanged throughout the study. The study was conducted in accordance with the guidelines of the Declaration of Helsinki and was approved by the local ethics committee (study number: 6233R). All patients provided written informed consent prior to enrolment.

### DBS Settings

In the DBS ON condition, unilateral bipolar DBS was continuously applied at 30 Hz to the left electrode, with a pulse amplitude of 3 mA. The pulse width was kept at the clinically programmed setting. Unilateral stimulation facilitated comparisons between the stimulated and unstimulated hemisphere, whereas bipolar stimulation minimized DBS-related artifacts in MEG recordings. In patients with monopolar therapeutic DBS, the cathode was changed from stimulator to the ring contact furthest from the active contact, usually the most dorsal contact. In patients receiving bipolar therapeutic stimulation, the contact pair remained unchanged. Prior to the recordings, DBS settings were assessed for side effects by a movement disorders neurologist.

### Electrode Localization

DBS electrodes were localized using the advanced processing pipeline (Horn et al., 2019) in Lead-DBS v3.2.1 (lead-dbs.org; (Horn & Kühn, 2015); RRID:SCR_002915). In short, postoperative CT images were linearly coregistered to preoperative MRIs (T1 and T2) using advanced normalization tools (ANTs; stnava.github.io/ANTs/; (Avants et al., 2011)). Coregistrations were inspected and refined if needed. A brain shift correction step was applied as implemented in Lead-DBS. All preoperative volumes were used to estimate a precise multispectral normalization to ICBM 2009b NLIN asymmetric (“MNI”) space (Fonov et al., 2011) applying the ANTs SyN Diffeomorphic Mapping (Avants et al., 2008) using the preset “effective: low variance default + subcortical refinement”. DBS electrode trajectories were traced in the CT image, either manually or automatically, using the PaCER method (Husch et al., 2018) or the TRAC/Core method. Following the semi-automatic placement of 3D models of DBS electrodes, their position was refined manually to match the CT artifacts produced by individual contacts. Borders between brain structures were provided by the DISTAL atlas (Ewert et al., 2018). Group visualizations were performed using the Lead group toolbox (Treu et al., 2020).

### Study Design

The study comprised two experimental conditions: continuous unilateral stimulation at 30 Hz (hereafter referred to as beta DBS) and DBS OFF. In each condition, patients performed a cued Go/NoGo task (see section Paradigm).

### MEG Recordings

MEG recordings were acquired using a 306-channel, whole-head MEG system (VectorView, MEGIN, Helsinki, Finland) with a sampling rate of 2000 Hz. Horizontal and vertical eye movements as well as muscle activity were simultaneously recorded using electrooculography and electromyography (EMG). Surface EMG electrodes were placed on the right and left forearms, with references positioned at the muscle tendons near the wrist. Additional surface electrodes were attached to the left chest to monitor cardiac activity. All corresponding reference electrodes were positioned over the cervical vertebrae.

### LFP Recordings

Five patients were implanted with a Medtronic Percept PC system. In those five patients, we recorded LFPs simultaneously with MEG in the BrainSense streaming mode. In principle, BrainSense technology enables simultaneous stimulation and LFP recording from contacts adjacent to the stimulating contact (Hnazaee et al., 2023), but only for stimulation frequencies below 50 Hz. As we applied 30 Hz stimulation, we had to restrict LFP recordings to the DBS OFF condition.

### Paradigm

Patients completed a visually cued Go/NoGo task, similar to that used in our previous work (Winkler et al., 2026) while seated in the MEG shielded room, with a button box positioned on a table in front of them. Visual stimuli were presented using PsychoPy (version 2023.2.3) in Python (3.12.0). For each stimulation condition (DBS OFF and beta DBS), the experiment comprised four blocks of 120 trials each. At the beginning of each session, individual reaction times were assessed using a sequence of Go trials. The mean reaction time across these trials was then used to determine the presentation durations of Go and NoGo stimuli in the subsequent experimental trials. Each trial began with a black fixation cross presented for 500 ms. Following fixation cross, the outline of a bar was shown on screen. The orientation of the bar predicted the upcoming target (Go or NoGo). Trials were defined as *congruent* if cue and target matched in category (i.e., a Go cue followed by a Go target or a NoGo cue followed by a NoGo target), and as *incongruent* if cue and target did not match. Cue–target pairings were probabilistic and had to be learned on task. Trial types were distributed as follows: 55% congruent Go, 12.5% incongruent Go, 20% congruent NoGo, and 12.5% incongruent NoGo.

After 500 ms, the bar was filled with either an orange or blue color, corresponding to the Go or NoGo target, which stayed on screen until a response was given or the trial ended. The trial duration was individualized based on the reaction times during the initial sequence of Go trials and was set to the mean reaction time plus four standard deviations of these reaction times. In Go trials, patients were instructed to press a button with their right index finger as quickly as possible. In case no response was given until the trial ended, we registered an omission error. In NoGo trials, patients were instructed to withhold any response. Any response within a NoGo trial was registered as a commission error. Following each trial, patients received feedback indicating whether their response was *correct or incorrect*, displayed for 1 s.

The attribution of bar orientation to the expected instruction (likely Go, likely NoGo) and of bar color to the actual instruction (Go, NoGo) was counterbalanced across patients. The order of DBS conditions was also counterbalanced across patients. Initially twelve patients started with DBS OFF and twelve with beta DBS. After the exclusion of the four patients, eleven patients remained who started with DBS OFF condition, whereas nine started with beta DBS. A schematic overview of the task is shown in Fig 2.

**Figure 2.**
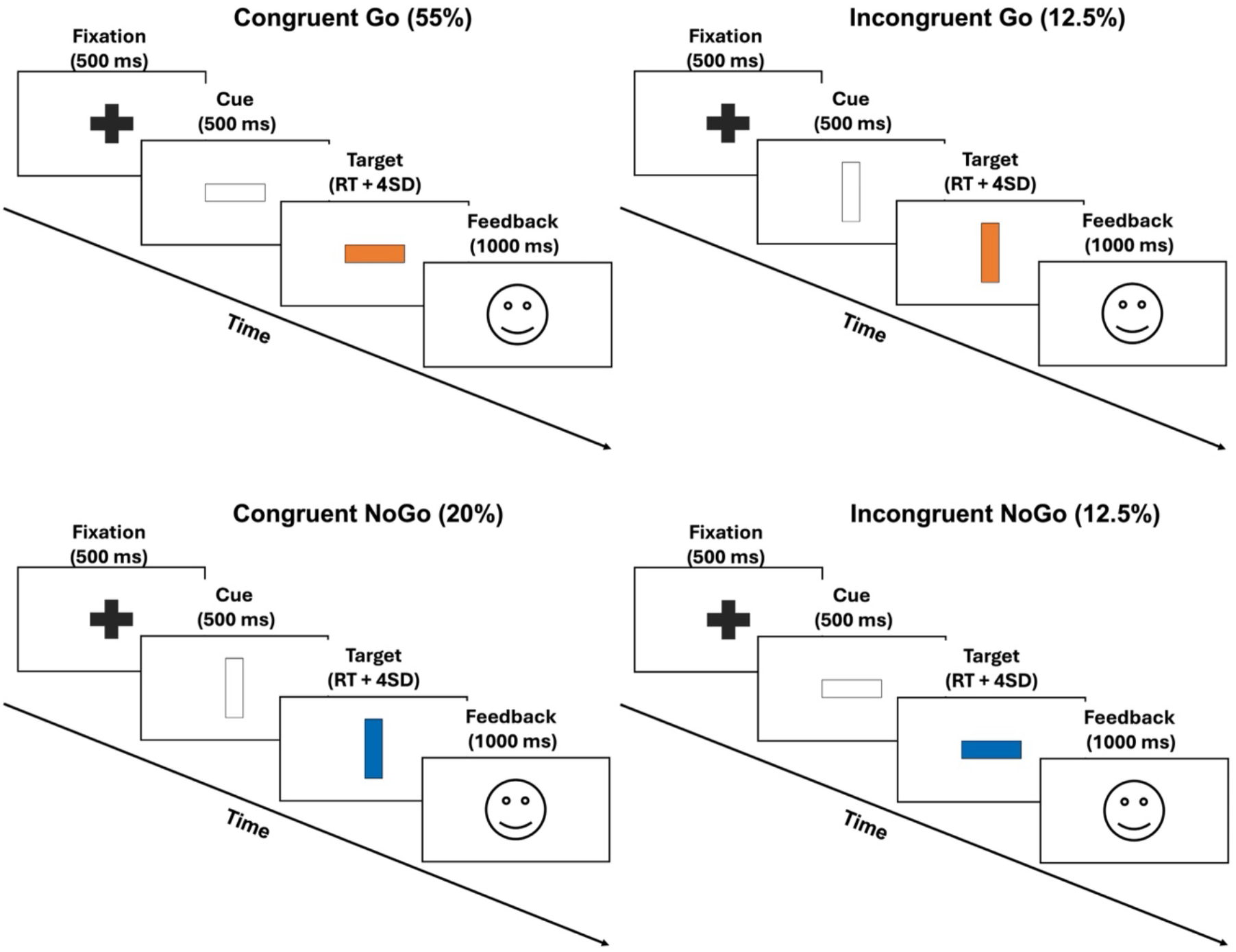
Cued Go/NoGo task. The orientation of the bar served as the cue (here: horizontal – predicting Go, vertical – predicting NoGo) and bar color defined the required response (here: orange – Go, blue –NoGo).

### Data Analysis

#### Preprocessing

MEG Data preprocessing and analysis were performed using the MNE-Python library (Gramfort et al., 2014). Initially, noisy MEG channels were identified by visual inspection and marked as bad channels. Temporal Signal Space Separation (tSSS), as implemented in MNE-Python’s Maxwell filtering, was subsequently applied to reduce external magnetic interference and reconstruct the signals of the channels marked as bad (Taulu & Simola, 2006). To match the sampling rate of the LFP recordings, MEG data were downsampled to 250 Hz. Both MEG and LFP signals were subsequently filtered using a high-pass cutoff at 1 Hz to remove slow drifts and a low-pass cutoff at 100 Hz. To temporally align LFP and MEG recordings, stimulation was briefly applied at the beginning and end of each experimental block. DBS reliably induces artifacts in both LFP and MEG, which served as synchronization markers (Hnazaee et al., 2023). Artifacts in the MEG data were further reduced using independent component analysis, with components reflecting non-neural activity removed before further analysis. Finally, the continuous data were segmented into epochs ranging from −3 to 3 s relative to cue onset (time point 0). Epochs containing residual artifacts were identified by visual inspection and excluded from further MEG analyses. The number of MEG trials remaining after this cleaning step for each trial type is reported in S1 Table.

#### Spectral and time-frequency analysis

Time–frequency representations were computed using Morlet wavelet convolution across frequencies from 1 to 124 Hz in 1-Hz steps. The number of wavelet cycles was adjusted as a function of frequency to maintain a constant temporal window of approximately 500 ms across frequencies.

#### Sensors of Interest

Sensor-level regions of interest (ROIs) were defined individually based on visual inspection of peri-movement beta suppression. For each participant, MEG sensors exhibiting a pronounced beta decrease around movement onset were selected. In all cases, the selected sensors were located over sensorimotor regions of the stimulated left hemisphere, contralateral to movement. On average, 16 sensors were selected per participant (*SD* = 4.88).

#### Task-related low-beta modulation

Our spectral analyses focused on task-related changes in cortical low-beta power (13–20 Hz), hereafter referred to as beta power or beta activity. This frequency range was selected based on the group-averaged time-frequency representations (see Fig. 5), which showed that task-related beta suppression and the subsequent rebound were most prominent within the low-beta range. This frequency band does not contain the stimulation frequency (30 Hz), thereby minimizing potential contamination by stimulation-related activity. Band-average beta power was averaged across predefined sensor-level ROIs.

#### Source reconstruction

MEG source reconstruction was performed using beamforming approaches implemented in MNE-Python. Individual T1-weighted MRI scans were co-registered to the MEG coordinate system, and anatomical models were generated using FreeSurfer. Forward solutions were computed based on realistic boundary element head models and surface-based cortical source spaces. Individual source estimates were morphed to the FreeSurfer *fsaverage* cortical surface for group-level analyses. Task-related source analyses were performed separately for correct Go and correct NoGo trials.

Broadband source time series were reconstructed using a linearly constrained minimum variance (LCMV) beamformer. Spatial filters were constructed with 5% regularization, unit-noise-gain normalization, depth weighting (1.0), reduced-rank computation, and max-power source orientation. The reconstructed source time series were subsequently band-pass filtered in the low-beta frequency range (13–20 Hz), and beta-band power was estimated using the squared magnitude of the Hilbert transform. Beta-band power time courses were extracted from a functional sensorimotor ROI. The ROI was defined by identifying the vertex showing the strongest task-related beta suppression in the group-average source estimate for correct Go trials, averaged across DBS conditions, and including all sources within a visually determined radius of 45 mm around this vertex.

Spatial distributions of movement-related beta suppression and rebound were reconstructed using Dynamic Imaging of Coherent Sources (DICS). The selection of time windows was based on the group-average dynamics of low-beta power in the sensorimotor ROI. For the suppression, we chose a time window ranging from target onset to time of maximal suppression (trough). For the rebound, we selected a window ranging from 1.5 to 2.0s, relative to cue onset.

Stimulation-related changes in beta activity independent of task events (baseline level) were quantified using source-level power estimates derived from the pre-movement fixation period, averaged across all trial types. Cross-spectral density (CSD) matrices were estimated in the low-beta frequency band (13–20 Hz) using multitaper spectral estimation. Spectral smoothing was adapted to the duration of the respective analysis window, using a bandwidth of 5 Hz for the shorter suppression windows and 3 Hz for the 0.5-s rebound and pre-movement fixation windows. DICS spatial filters were computed using the same beamformer settings as for the LCMV analysis.

#### EMG-Analysis

EMG signals were band-pass filtered at 20–250 Hz, notch-filtered at 50 and 100 Hz, rectified, and low-pass filtered at 10 Hz to obtain the EMG envelope. For each correct Go trial, EMG onset was detected using a trial-specific threshold defined as the baseline median during the pre-target fixation period plus 1.5 times a robust estimate of baseline variability based on the median absolute deviation (MAD). To distinguish sustained muscle activation from brief fluctuations, onset was identified by searching backward from the maximum positive slope preceding the selected EMG peak for the last period of ≥30 ms of sub-threshold activity. Movement onset was then defined as the first subsequent threshold crossing that remained above threshold for ≥20 ms. If no such sub-threshold period was found, the onset search started at target onset. We defined movement execution time (MET) as the interval from EMG onset to the button press.

#### Statistical Analyses

All statistical analyses were performed in R (version 4.1.3).

#### Behavior

Reaction times (RTs) in correct Go trials were analyzed at the single-trial level using a linear mixed-effects model (LMM) with log10-transformed RTs as the dependent variable. The log-transformation was used to account for inherently positively skewed reaction time distributions. Errors were analyzed jointly across Go and NoGo trials at the single-trial level using a generalized mixed effects logistic regression model (GLMM; logit link). Correct trials were coded as 0 and errors as 1. Fixed effects included DBS condition, cue–target congruency, target type, and all two-way and three-way interactions. All predictors were effect-coded: beta DBS = +0.5 and DBS OFF = −0.5; congruent = +0.5 and incongruent = −0.5; NoGo = +0.5 and Go = −0.5. The model allowed random intercepts over participants but fixed slopes. Significant two-way interactions were followed up using pairwise contrasts of estimated marginal means, averaged over the levels of the remaining factor. Contrasts comparisons were corrected for multiple comparisons using the Holm adjustment. For interpretability reasons we report results on the probability scale i.e. back-transformed from the logit space.

METs were analyzed separately at the single-trial level using a separate LMMs with log10-transformed latencies as the dependent variables in the subset of participants with available EMG data (*n* = 19). For the RT and MET models, fixed effects included DBS condition and cue-target congruency, as well as their interaction, with the same effect coding as described above. Only random intercepts for patients were included. For the RT and MET analyses degrees of freedom and *p*-values were obtained using the Satterthwaite approximation as implemented in the *lmerTest* package (version 3.1) (Kuznetsova et al., 2017). For the binomial GLMM statistical inference for fixed effects was based on Wald z-tests, as implemented in lme4 (Bates et al., 2015). Statistical significance was set at α = 0.05.

For visualization, estimated marginal means were obtained using the emmeans package (Lenth, 2023) and plotted using ggplot2 (version 3.3.3) (Wickham, 2016). Estimates from the RT and MET models were backtransformed from the log10 scale and are presented in milliseconds with 95% confidence intervals. For the error model, estimated marginal probabilities were backtransformed from the logit scale and are presented as error probabilities with 95% confidence intervals. Additional statistical analyses, including Spearman’s rank correlations, were performed using the *stats* and base packages in R. Spearman correlations were used due to violations of the normality assumption.

#### Computational modelling of reaction time distributions

As additional, exploratory analyses, we fitted different variants of a Shifted-Wald model to the observed reaction times of the correct Go trials of the task. The model was set up to correspond to a drift diffusion model with a single (upper) threshold in order to allow comparability with existing literature on the effects of STN DBS on mechanisms of evidence accumulation (Cavanagh et al., 2011; Frank et al., 2007; Herz et al., 2024; Herz et al., 2018). As it is usually done in reaction time modelling of Go/NoGo data we did not include NoGo trials in those analyses (Miller et al., 2018; Yang et al., 2023). Arguably, the active decision to withhold response in a NoGo trial represents a different cognitive process than the mere slowing of evidence accumulation that is not accounted for in simple sequential sampling models (Gomez et al., 2007).

Models were implemented using custom Stan (Carpenter et al., 2017) softwares and *rstan* (Stan Development Team, 2024), the Stan interface package to R. As the Shifted-Wald distribution is not natively implemented in Stan, we used and adapted an openly available implementation of its log-target density function (Faulkenberry, n.d.). Models were fitted within a hierarchical Bayesian framework (e.g., Ahn et al., 2017; Wiecki et al., 2013) using non-centred parametrizations and literature informed priors (Matzke & Wagenmakers, 2009). As it is traditionally done, we refer here to group-level parameters as hyperparameters.

In a first step, we compared different model parametrizations to identify how the congruency impacted evidence accumulation in time (see Supporting Information). Having established that the congruency mainly acted on boundary separations i.e. response caution, we used a hierarchical Shifted-Wald model with four hyperparameters for between group inference: the non-decision time *ndt*, that encompasses the time not allocated to evidence accumulation i.e. stimulus encoding and execution of motor responses, the drift rate *γ* which corresponds to the average rate at which evidence is accumulating upwards towards the response threshold and two boundary separations. The boundary separation was allowed to vary over the levels of congruency, meaning the model considered two separate boundaries depending on the congruency in a trial *a*_congruent_ and *a*_incongruent_.

Models were fitted to observed data using No-U-turn Hamiltonian Markov Chain Monte Carlo (MCMC) sampling. Fitting was done with four independent chains that ran for 2000 iterations, with the first half being discarded. Chains were concatenated for a total of 4000 posterior draws used for inference. Adequate convergence of chains was insured with all *R̂* values < 1.05 (Gelman & Rubin, 1992). For posterior inference on the effect of beta DBS on mechanisms of evidence accumulation, we used posterior parameter distributions. To this end, we used posterior difference distributions obtained by subtracting posterior draws from one parameter by the other (e.g., Aylward et al., 2019; Hubschmid et al., 2025). Traditionally, a difference is considered significant when the 95% of the highest density interval of the difference density (HDI-DD) does not overlap with the point of indifference (0). Importantly, those analyses were unplanned and therefore no simulation-based calibration were performed (Wilson & Collins, 2019). Therefore, those results should not be generalized without precaution.

## Results

To characterize the behavioral effects of cue–target congruency and beta DBS, we examined reaction times and error rates as complementary measures of task performance.

### Reaction times and computational modelling

As expected in a cued behavioral paradigm, patients responded more slowly when cue and target were incongruent (fixed effect of congruency: *β = −*0.018*, SE* = 0.003*, t* = −6.13*, p* < .001; Fig. 3A). Interestingly, beta DBS had a similar effect: it prolonged reaction times relative to DBS OFF (fixed effect of DBS: *β* = 0.008, *SE* = 0.003, *t* = 2.73, *p* = .006; Fig. 3A). There was no significant interaction between DBS and cue–target congruency (*β* = 0.001, *SE* = 0.006, *t* = 0.106, *p* = .915). These findings indicate that beta DBS slowed down either decision-making, movement execution, or both. In order to disentangle this, we investigated the EMG recordings and applied Shifted-Wald modelling. MET, defined as the latency between EMG response onset and the button press, was significantly prolonged during beta DBS compared with DBS OFF *(β* = 0.022, *SE* = 0.006, *t* = 3.87, *p* < .001; Fig. 3B), suggesting slowed movement execution. In contrast, congruency did not significantly affect MET *(β* = 0.007, *SE* = 0.006, *t* = 1.27, *p* = .204; Fig. 4B), and there was no significant interaction between congruency and DBS (*β* = −0.021, *SE* = 0.011, *t* = −1.90, *p* = .057). Interestingly, patients took longer to execute the button press during beta DBS, even though they initiated their response earlier, as indicated by shorter EMG onset latencies (S1 Figure).

**Figure 3.**
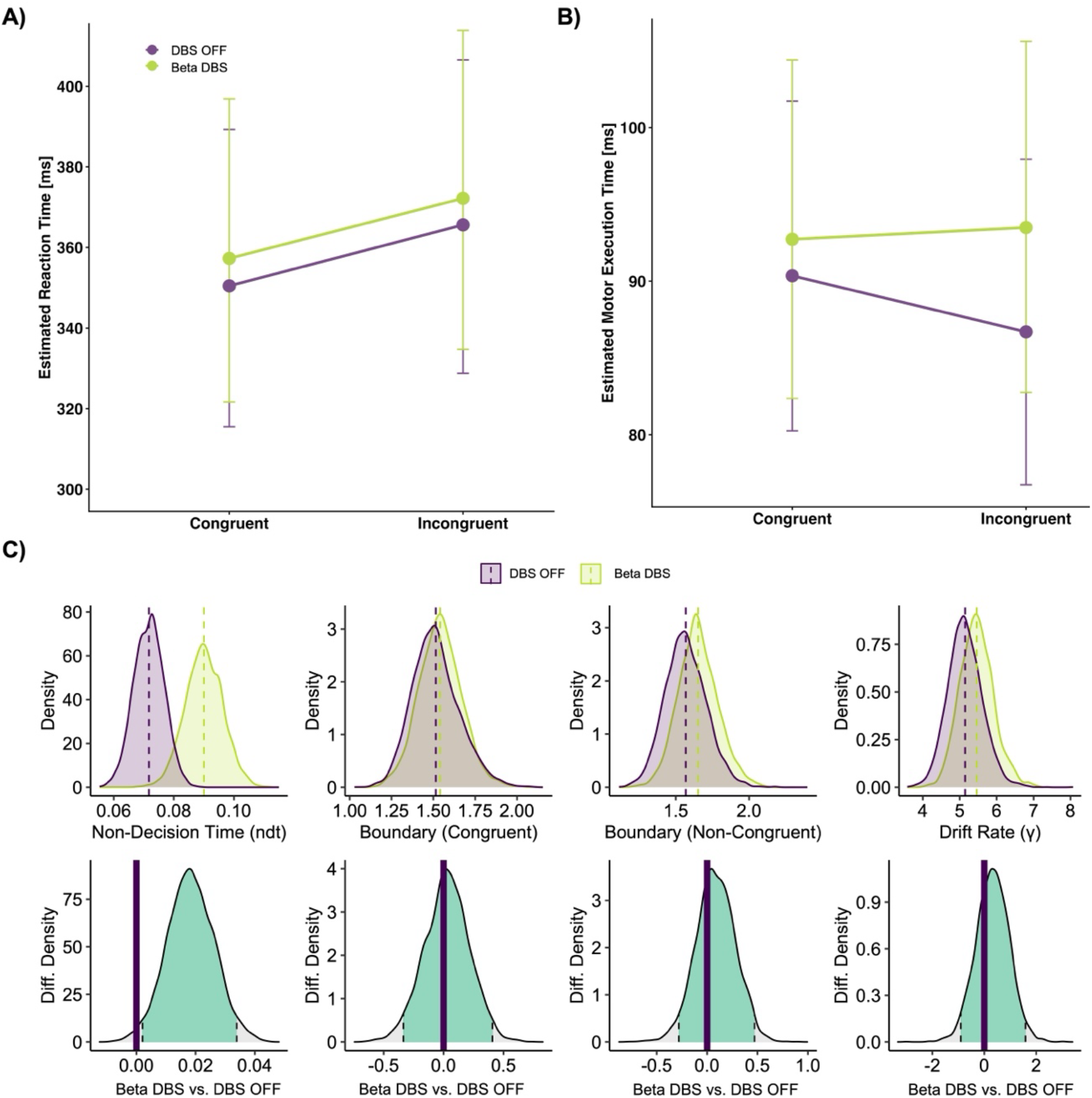
Effects of beta DBS and cue–target congruency on reaction time and its underlying components. (A) Effects of beta DBS and cue–target congruency on reaction times. B) Effects of beta DBS and cue–target congruency on movement execution time (MET). In (A) and (B), points represent back-transformed model-estimated marginal means and error bars indicate 95% confidence intervals. (C) Shifted-Wald modelling. For all plots, the upper row shows the posterior distribution of model hyperparameters (group-level parameters). The lower row shows the corresponding difference densities and corresponding highest density intervals (HDI-DD; dashed vertical lines). A group difference is considered significant when the HDI-DD does not contain zero (blue vertical line).

**Figure 4.**
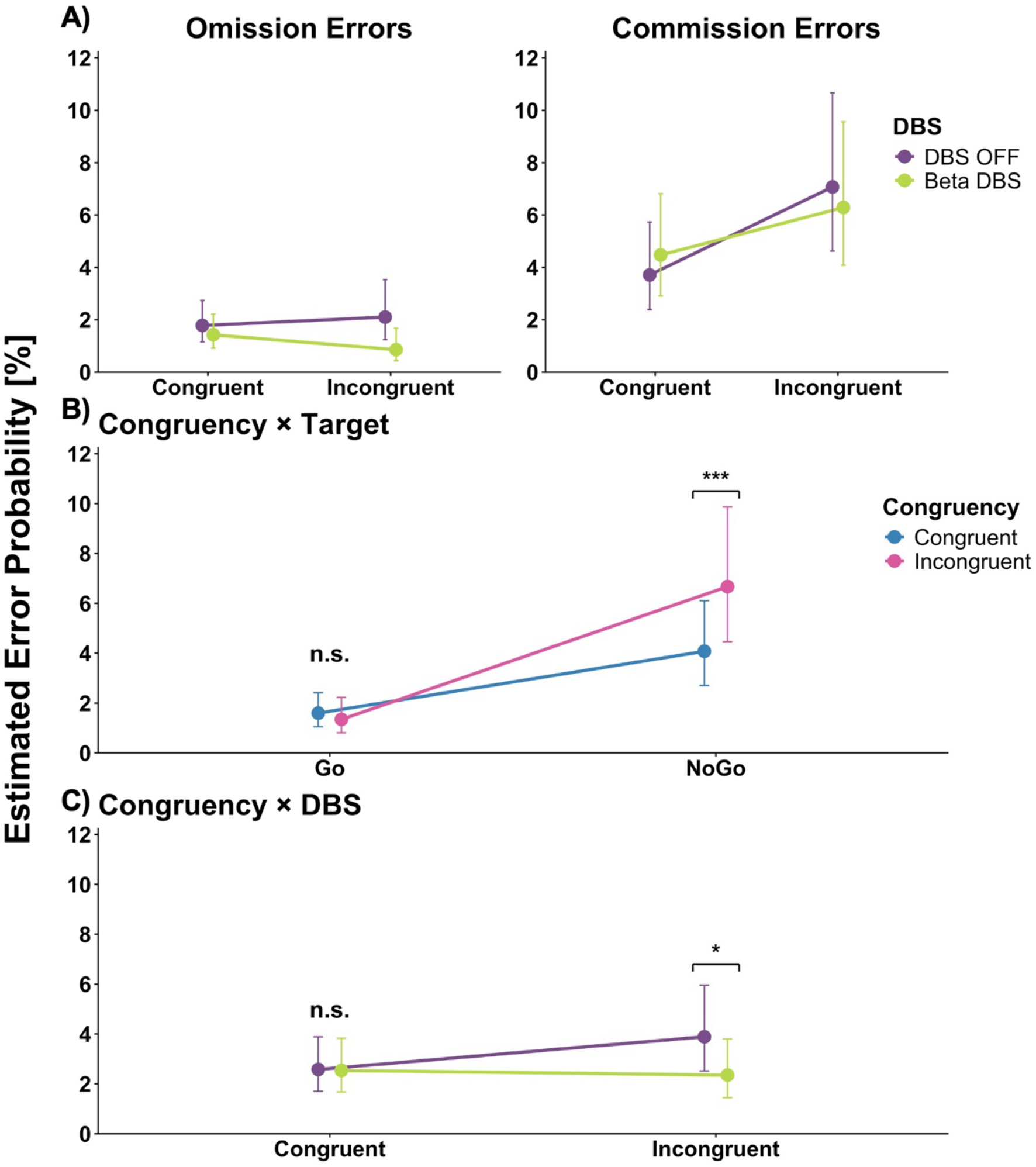
Effects of beta DBS, cue–target congruency, and target type on error probability. **(A)** Model-estimated error probabilities across all experimental conditions. **(B)** Congruency × target interaction, averaged across DBS conditions. **(C)** Congruency × DBS interaction, averaged across Go and NoGo trials. Error bars indicate 95% confidence intervals. **\*** *p* < .05, **\*\*** *p* < .01, **\*\*\*** *p* < .001; n.s., not significant.

Computational modeling results were consistent with beta DBS acting mainly on the motor response. Non-decision time, i.e., processes not involved in evidence accumulation, was significantly increased under beta DBS compared to DBS OFF (HDI-DD: lower = 0.002, upper = 0.034), whereas differences in decision boundary and drift rate were less pronounced (Fig. 3C). Overall, this indicates converging evidence across all analyses of reaction time distributions that beta DBS mainly acts on motor execution.

### Error rates

As expected, most errors occurred in NoGo trials (fixed effect of target: *β* = 1.310, *SE* = 0.105, *z* = 12.47, *p* < .001, Fig. 4A), particularly in incongruent ones. In other words, patients failed to withhold their response when expecting a Go target. Statistically, this was reflected by an interaction between congruency and target (Fig. 4B; *β* = −0.694, *SE* = 0.210, *z* = −3.30, *p* < .001). If beta DBS was to boost response inhibition, one would expect it to reduce this kind of error selectively. What we found however, was that beta DBS reduced commission (NoGo) and omission errors (Go) alike, if the target was preceded by a misleading cue (Fig. 4A). This was further reflected by an interaction between congruency and DBS (*β* = 0.503, *SE* = 0.210, *z* = 2.40, *p* = .017, Fig. 4C).

A possible explanation for these findings is that beta DBS reduced cue dependence, resulting in a better overall performance in case of misleading cues. Note that reduced cue dependence should turn into a disadvantage when cues are veridical. Consistent with a lost advantage, beta DBS elevated the error rate slightly in congruent NoGo trials (Fig 4B). Congruent Go trials, in contrast, were unaffected by DBS, suggesting that a veridical Go cue had not afforded an advantage in the first place. This appears plausible as pressing the button was the default response in this paradigm. Due to the opposite effects on congruent and incongruent NoGo trials, the average effect of beta DBS was close to zero in the NoGo condition. Such opposite effects were not overserved for the Go condition (Fig. 4B), leading to an interaction between DBS and target (*β* = 0.602, *SE* = 0.210, *z* = 2.87, *p* = .004). All model estimates and follow-up contrasts are reported in Tables 1 and 2.

**Table 1.**
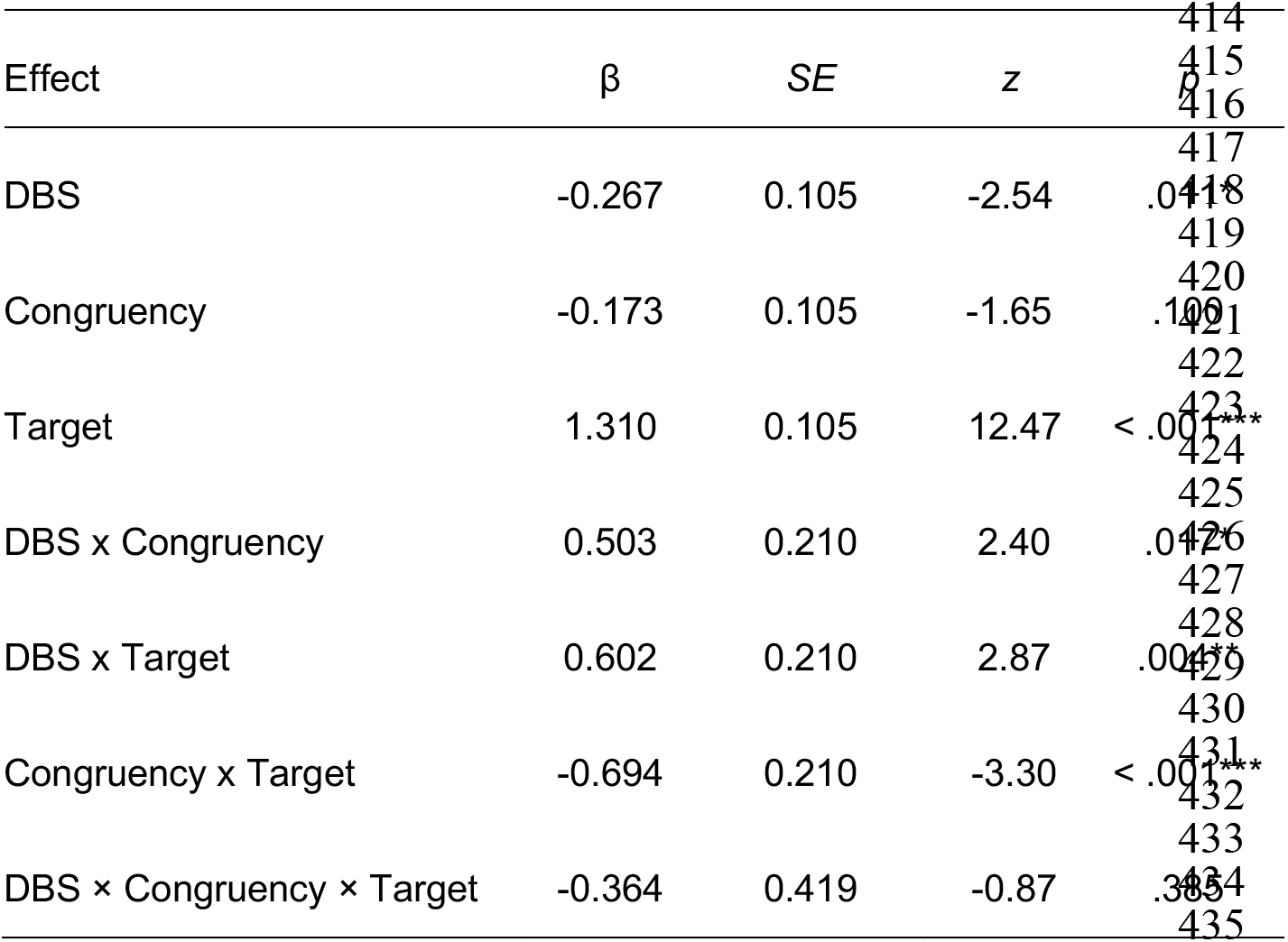
Fixed effects from the binomial GLMM of error probability.

**Table 2.**
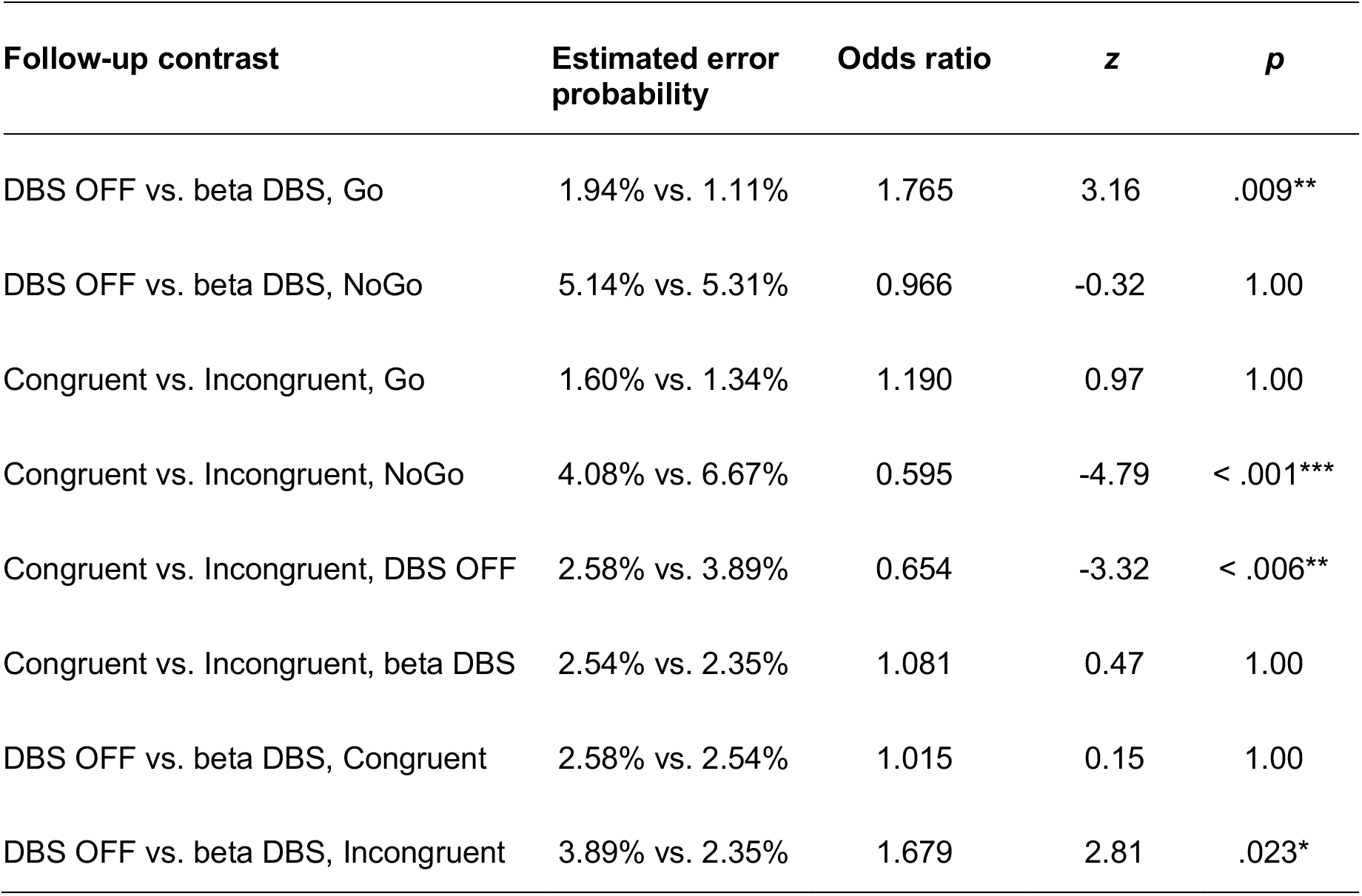
Holm-adjusted post-hoc comparisons of estimated marginal mean from the binomial GLMM.

| **Follow-up contrast** | **Estimated error probability** | **Odds ratio** | ***z*** | ***p*** |
|---|---|---|---|---|
| DBS OFF vs. beta DBS, Go | 1.94% vs. 1.11% | 1.765 | 3.16 | .009** |
| DBS OFF vs. beta DBS, NoGo | 5.14% vs. 5.31% | 0.966 | -0.32 | 1.00 |
| Congruent vs. Incongruent, Go | 1.60% vs. 1.34% | 1.190 | 0.97 | 1.00 |
| Congruent vs. Incongruent, NoGo | 4.08% vs. 6.67% | 0.595 | -4.79 | < .001*** |
| Congruent vs. Incongruent, DBS OFF | 2.58% vs. 3.89% | 0.654 | -3.32 | < .006** |
| Congruent vs. Incongruent, beta DBS | 2.54% vs. 2.35% | 1.081 | 0.47 | 1.00 |
| DBS OFF vs. beta DBS, Congruent | 2.58% vs. 2.54% | 1.015 | 0.15 | 1.00 |
| DBS OFF vs. beta DBS, Incongruent | 3.89% vs. 2.35% | 1.679 | 2.81 | .023* |

DBS-induced increases in reaction time were associated with reductions in commission error rates (Spearman’s ρ = −0.47, *p* = .036). This association was particularly apparent in incongruent trials, i.e. a stronger slowing in Go trials was associated with better performance in incongruent NoGo trials (S2 Figure). This indicates that the DBS-induced slowing might have afforded more time for aborting an already prepared response.

### Cortical beta dynamics

We first characterized task-related beta dynamics during response execution and inhibition. Time–frequency representations were computed from sensor-level ROIs over the left sensorimotor cortex, contralateral to movement and ipsilateral to stimulation. Across stimulation conditions, correct Go trials were characterized by a stronger and longer-lasting suppression of beta power following cue and target presentation, followed by a pronounced rebound. Correct NoGo trials, in contrast, showed substantially weaker and shorter-lasting beta suppression and a less pronounced beta rebound (Fig. 5). Source-level analyses localized task-related beta suppression predominantly to the left sensorimotor cortex in both Go and NoGo trials. The subsequent beta rebound also involved left sensorimotor regions, with additional activity observed in posterior cortical regions (S3 Figure).

**Figure 5.**
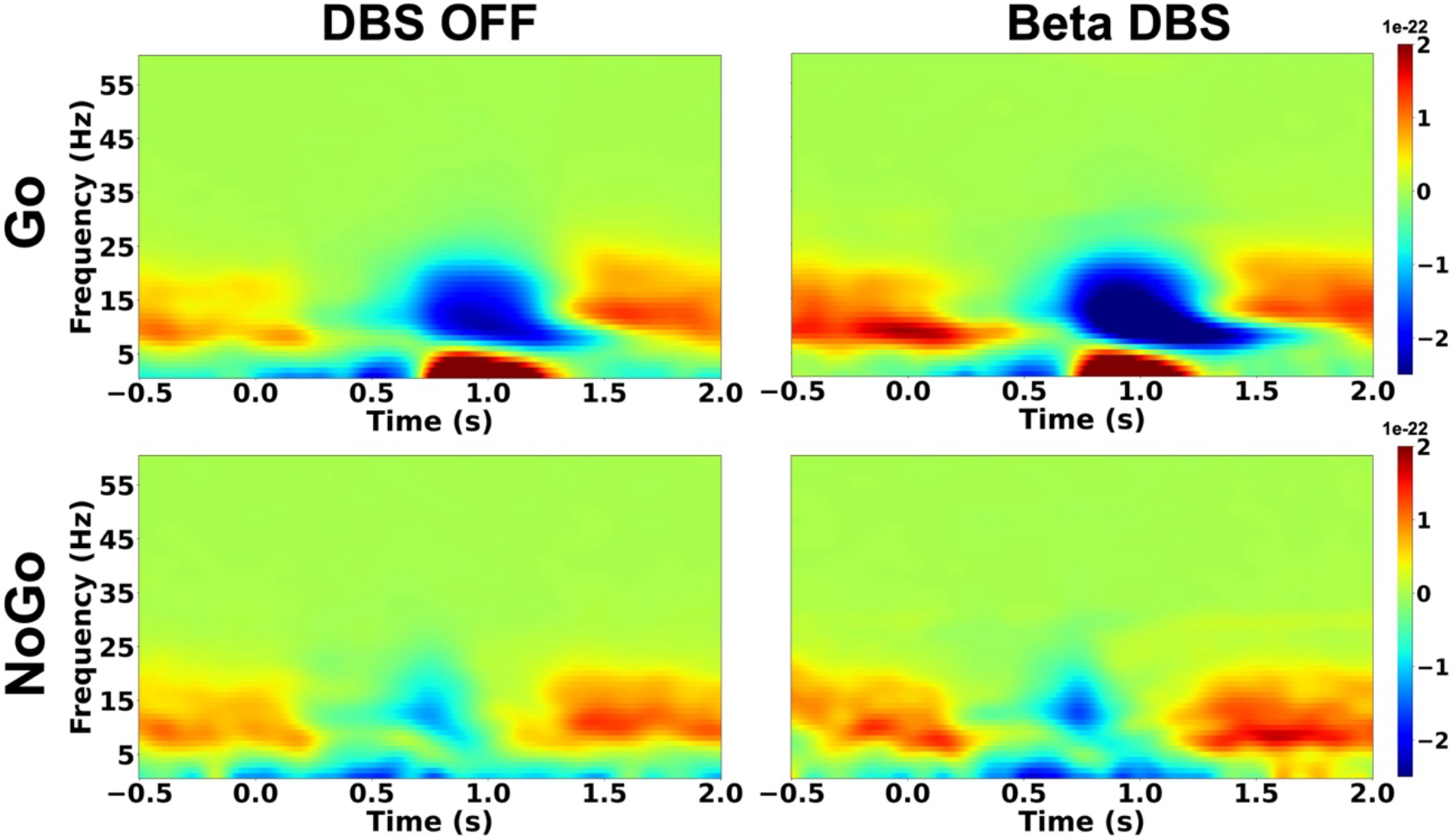
Time–frequency representation of cortical oscillatory activity in the cued Go/NoGo task. Baseline-corrected, group-average time–frequency spectra derived from the contralateral sensorimotor sensor-ROI cluster, shown for DBS OFF and beta DBS separately. Power estimates were baseline-corrected by subtracting the mean power computed across all trial types (i.e. correct and incorrect, congruent and incongruent Go and NoGo trials) and across all time points within those trials. Time point 0 indicates cue onset. Trials were pooled across congruency conditions. Only correct trials were included.

### Subthalamic beta dynamics

To explore whether similar beta dynamics were present subcortically, we analyzed simultaneous STN local field potentials (LFPs) in a subset of five patients implanted with a sensing-capable DBS system in the DBS OFF condition (Fig. 6A). In contrast to sensorimotor cortex (Fig. 6B), STN beta activity appeared to be modulated not only by the target, but also by the cue. Specifically, STN beta power decreased following preparatory Go cues and increased after unexpected NoGo targets. In incongruent Go trials, beta power decreased after unexpected Go targets. These patterns are broadly consistent with previous reports linking STN beta oscillations to proactive and reactive inhibitory control, respectively (Benis et al., 2014). Due to the small sample size, these findings should be considered exploratory and were not statistically evaluated.

**Figure 6.**
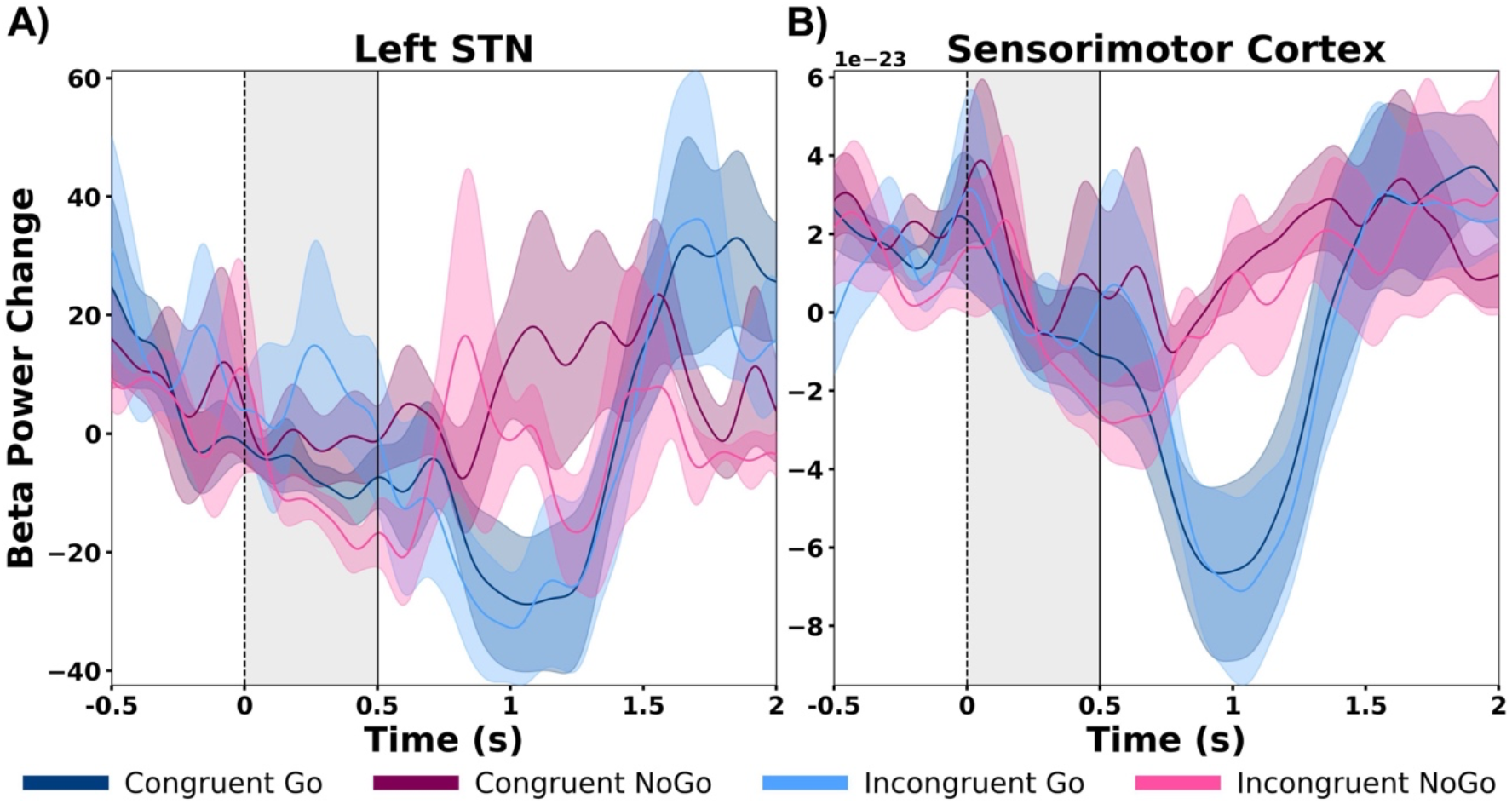
Time courses of subthalamic and cortical beta power (13-20 Hz) in the cued Go/NoGo task. Baseline-corrected group-average beta power in the stimulated, left STN (A) and in contralateral sensorimotor cortex (B), shown for congruent and incongruent Go and NoGo trials in DBS OFF. Baseline correction was performed as described in Fig. 5. The vertical dashed line at 0 s indicates cue onset, and the solid black line at 0.5 s indicates the target onset. The gray-shaded interval marks the cue presentation period.

### Stimulation-related increases in beta activity are associated with behavioral slowing

In our previous work (Werner et al., 2025), we found that beta-band DBS increased cortical beta activity, and that increase was proportional to the slowing of self-paced movement. Here, we examined whether these effects would generalize to the present, independent cohort performing a cued Go/NoGo task. Source-level contrasts revealed increased beta power when beta DBS was on, compared to DBS OFF, predominantly within the stimulated left hemisphere, peaking in the left dorsal premotor cortex (Fig. 7A). Beta DBS affected cortical beta power in the pre-movement phase, while the minimum reached during task-related beta power suppression remained unchanged (see S4 Figure). Higher cortical beta power was associated with longer reaction times when beta DBS was switched on (Spearman’s ρ = 0.66, *p* = .002), whereas no significant relationship was observed in DBS OFF (Spearman’s ρ = 0.10, *p* = .682; Fig. 6B).

**Figure 7.**
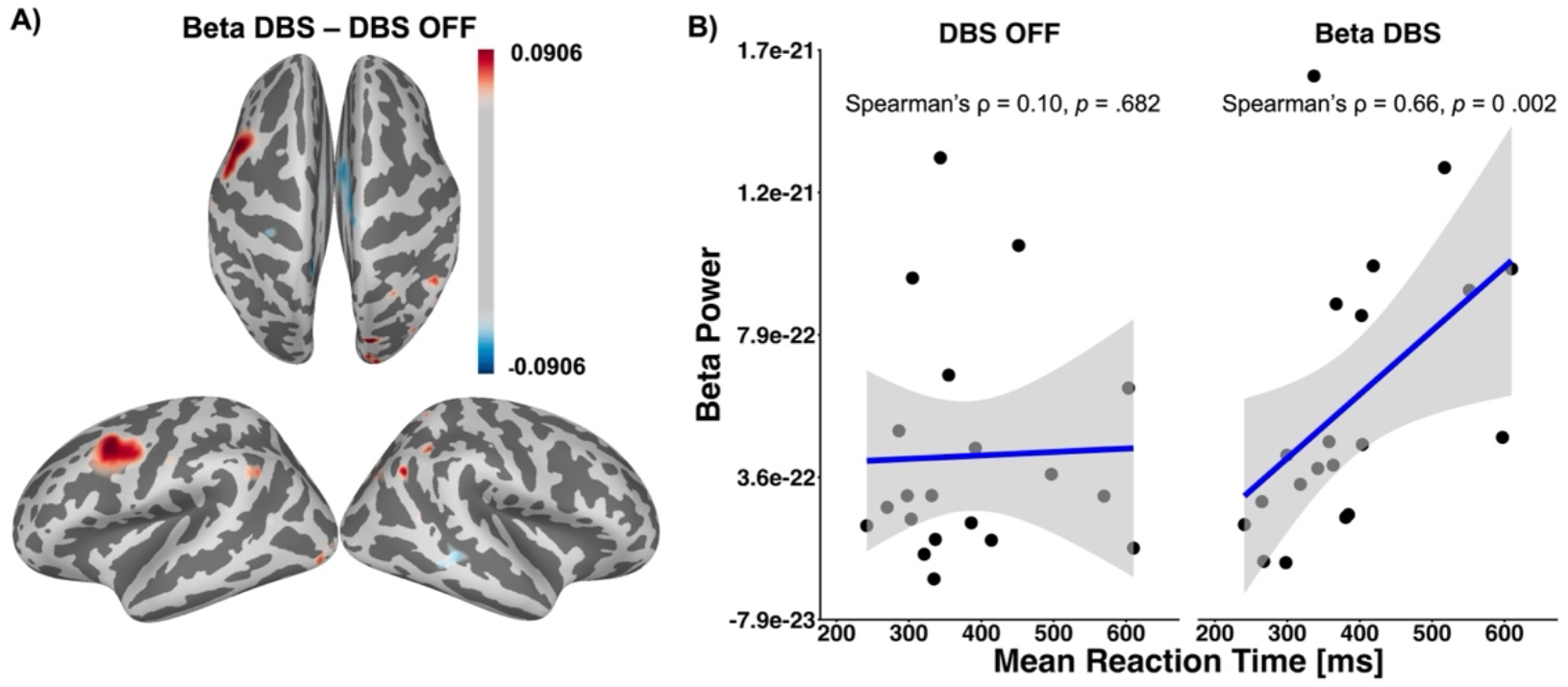
Stimulation-related increases in cortical beta activity and their relationship to behavioral slowing. (A) Source-level contrast of beta power (13–20 Hz) during the pre-movement fixation period (−0.5–0 s relative to cue onset), shown as the difference in log-transformed beta power between beta DBS and DBS OFF. Positive values indicate higher beta power with beta DBS. (B) Relationship between mean beta power in the fixation phase and reaction times in correct Go trials for DBS OFF and beta DBS. Each dot represents one patient. Blue lines indicate linear regression fits, and shaded areas represent the corresponding 95% confidence intervals.

## Discussion

In the present study, we applied DBS at 30 Hz in a cued Go/NoGo paradigm and found that the stimulation increased motor cortical beta power, slowed down responses and reduced errors in incongruent Go and NoGo trials. These effects were correlated, suggesting a causal chain of effects. Alternatively, beta DBS might have acted as the common cause of two independent effects, one being primarily motor (the slowing) and the other being cognitive (reduced error rate). Nonetheless, the improvement in Go trials emphasizes that beta DBS supports not only response withholding, but also response initiation. We suggest reduced cue reliance as the possible explanation for this general improvement.

### Beta DBS prolongs reactions and self-paced movements

Similar to our previous work in an independent cohort (Werner et al., 2025), beta DBS caused an increase of cortical beta power and a proportional slowing of movement. These findings provide further causal evidence for the concept of beta oscillations being “antikinetic” (Brown, 2003) meaning that their amplitude modifies movement vigor (e.g., Hawa et al., 2025; Joundi et al., 2012; Pogosyan et al., 2009; Torrecillos et al., 2018; Werner et al., 2025).

PD is characterized by an excess of beta oscillations (Kuhn et al., 2006; Neumann et al., 2016), and this might be the reason for, or a correlate of bradykinesia (Brown, 2003; Chen et al., 2007; van Wijk et al., 2016; Yao et al., 2025). It is important to note, however, that bradykinesia is typically assessed during self-paced movements. Reaction time was found to be comparable for PD patients and healthy controls in some studies (Cohen et al., 2015), emphasizing the need to consider self-paced and externally triggered movement separately. Here, we demonstrate that beta DBS prolongs reaction time in a cued Go/NoGo task. Our EMG analysis and Shifted-Wald modelling suggest that beta DBS primarily affected motor execution rather than decision-making, as reflected by increased non-decision times. In contrast, previous findings showed reduced non-decision times under 130 Hz DBS (Hubschmid et al., 2026), suggesting that the effects of DBS on motor execution may depend on stimulation frequency.

Consistent with a motor effect, the DBS-induced beta power increase localized to lateral frontal regions encompassing premotor and primary motor areas, ipsilateral to stimulation and contralateral to the response hand. Together, these findings suggest that beta DBS will slow down movement by acting on motor and premotor cortex, regardless of whether the movement is externally triggered or self-paced.

### Potential mechanisms underlying the slowing of movement

But how does beta DBS achieve a slowing of movement? The circumstances under which this effect is observed may shed some light on this question. Consistent with previous studies highlighting the importance of pre-stimulus beta activity (Chandrasekaran et al., 2019; Zhang, Wang, et al., 2008), we found beta DBS to increase beta activity in the baseline period (fixation cross). During movement, when beta oscillations were maximally suppressed, there was no difference between DBS OFF and beta DBS. These observations support previous works claiming that beta power needs to fall below an absolute threshold for movement to occur (Heinrichs-Graham & Wilson, 2016). By increasing baseline levels, beta DBS might cause the need for a stronger pre-movement suppression, which arguably takes more time.

### The role of beta oscillations in response inhibition

We found cortical beta power to differentiate between Go and NoGo trials, and beta stimulation to reduce commission errors in incongruent trials. These findings support the general notion that beta oscillations play a key role in movement stopping and withholding (e.g., Alegre, de Gurtubay, et al., 2004; Diesburg et al., 2021; Ray et al., 2012; Swann et al., 2009).

Beyond its undisputed role in motor control, it has been suggested that the inhibitory nature of beta oscillations translates to non-motor domains (Engel & Fries, 2010; Lundqvist et al., 2024; Schmidt et al., 2019; Wessel & Anderson, 2023). Alpha/low-beta power decreases during episodic memory encoding and retrieval (Griffiths et al., 2021), while prefrontal beta bursts are suppressed during working memory encoding (Lundqvist et al., 2016) and readout (Lundqvist et al., 2018). In visuo-spatial processing, beta oscillations shield attention from the influence of salient distractors (Dubey et al., 2023).

Building on the above concept, we hypothesized that beta DBS would selectively boost response inhibition in our cued Go/NoGo task. In this case, one would expect the effect of beta DBS to depend mostly on the trial type (Go or NoGo). More specifically, one would expect fewer errors in NoGo trials (commission errors), perhaps at the cost of more errors in Go trials (omission errors), due to the enhanced response inhibition. What we found, however, was that the effect of beta DBS on error rates depended mostly on the cue. The stimulation reduced errors in trials with misleading cues, no matter if they were Go or NoGo trials. We therefore conclude that beta DBS reduced the influence of the cue. Our observations are consistent with recent findings by Kricheldorff et al. (2025), who also reported beta DBS to improve performance in both Go and NoGo trials.

Notably, in our paradigm, the cue was supposed to be helpful in a specific kind of trial: the congruent NoGo trial. In this situation, participants are warned that a rare NoGo target is about to appear, encouraging them to disengage from default responding. Interestingly, beta DBS harmed performance in this situation only, which we interpret as a further indication for reduced cue usage. More broadly, this interpretation is consistent with the notion that beta oscillations are involved not only in functional inhibition, but also in the endogenous (re)activation of task-relevant representations, including task rules and decision-related information (Spitzer & Haegens, 2017).

### The relationship between slowing and performance improvement

It is important to keep in mind that the above findings relate to error rates rather than reaction time. For the latter, we did not observe any interaction between DBS and congruency, meaning that beta DBS slowed down responses independent of the cue. It appears that the general slowing affected performance, given the correlation between DBS-induced changes in RT and commission error rate. This correlation was mostly driven by incongruent NoGo trials, indicating that the DBS-induced slowing provided the patients with more time to abort an already prepared response. In that sense, the performance improvement could be considered a side-effect of the motor delay.

How exactly this delay affords an improvement in both Go and NoGo trials is a matter of speculation. In line with the sequential sampling framework (Forstmann et al., 2016) and previous evidence on the effects of 130 Hz DBS on response caution (e.g., Cavanagh et al., 2011; Frank et al., 2007; Herz et al., 2024; Herz et al., 2018), we would have expected that beta DBS would increase boundary separations, thereby providing decisionmakers with enough time for functional inhibition in NoGo trials. The current modeling approach pointed to an effect on non-decision time rather than boundaries, however, suggesting a different mechanism. It should be noted however, that Go/NoGo decisions are not perfectly modeled with the current approach, because it relies on reaction times, which are not available for NoGo trials. Clarifying the mechanism further would require carefully designed future experiments or analytical approaches that go beyond simple sequential sampling models (Gomez et al., 2007).

Alternative to being two sides of the same coin, it is conceivable that the motor slowing and the performance gain are independent effects, mediated by different pathways. Although limited by the small sample size (*n* = 5), our STN recordings suggest that, unlike sensorimotor cortical beta activity, subthalamic beta activity was modulated by both cue-based expectations and subsequent target demands, potentially reflecting the adjustment of motor responses to expected and unexpected action requirement (Alegre et al., 2013; Benis et al., 2014). This interpretation is compatible with previous evidence linking the STN to proactive and reactive inhibitory control (Aron, 2011) and STN beta activity to the temporary suppression of motor output during response conflict (Brittain et al., 2012). One possibility is that beta DBS shifted the response mode towards reactive control by modulating the STN and connected prefrontal areas (Aron, 2011; Aron et al., 2016; Soh et al., 2026; Wessel & Anderson, 2023), while simultaneously modulating frontal motor-related regions, inducing a slowing of movement. In this scenario, both effects are causally unrelated but correlate because they have a common driver. This interpretation would require further support. Here, subthalamic recordings were available only during DBS OFF in a small subset of patients, preventing an assessment of DBS-induced changes in STN beta activity.

### Conclusions

In conclusion, our study demonstrates that DBS in the beta band leads to slower reactions and improved response control. Interestingly, the improvement was cue-dependent and not limited to trials requiring inhibition. These observations highlight the complexities of interactions between cognition and motor control. Any intervention modifying either one is likely to have consequences for the other, and disentangling these effects will require further, carefully designed experiments.

## Supporting Information

**S1 Table:** Number of blocks and trials per condition and patient included in MEG analyses.

| ID | Number of blocks (DBS OFF; DBS ON) | Congruent Go Correct (DBS OFF; DBS ON) | Congruent Go Incorrect (DBS OFF; DBS ON) | Incongruent Go Correct (DBS OFF; DBS ON) | Incongruent Go Incorrect (DBS OFF; DBS ON) | Congruent NoGo Correct (DBS OFF; DBS ON) | Congruent NoGo Incorrect (DBS OFF; DBS ON) | Incongruent NoGo Correct (DBS OFF; DBS ON) | Incongruent NoGo Incorrect (DBS OFF; DBS ON) |
|---|---|---|---|---|---|---|---|---|---|
| 1 | 4; 4 | 248; 260 | 5; 4 | 58; 58 | 0; 1 | 86; 92 | 1; 3 | 52; 58 | 6; 1 |
| 2 | 4; 4 | 208; 264 | 3; 0 | 48; 60 | 0; 0 | 76; 92 | 2; 3 | 48; 55 | 2; 5 |
| 3 | 3; 3 | 168; 138 | 2; 10 | 37; 33 | 0; 2 | 61; 60 | 4; 4 | 39; 37 | 3; 4 |
| 4 | 4; 4 | 259; 235 | 1; 5 | 60; 48 | 0; 2 | 81; 79 | 15; 12 | 43; 55 | 16; 4 |
| 5 | 4; 4 | 256; 260 | 8; 4 | 60; 60 | 0; 0 | 96; 95 | 0; 0 | 60; 59 | 0; 0 |
| 6 | 4; 4 | 185; 260 | 14; 3 | 43; 60 | 4; 0 | 68; 92 | 0; 4 | 43; 48 | 1; 12 |
| 7 | 2; 2 | 129; 131 | 1; 0 | 27; 28 | 1; 0 | 46; 41 | 1; 6 | 22; 25 | 7; 3 |
| 8 | 4; 4 | 243; 260 | 14; 3 | 57; 60 | 2; 0 | 93; 92 | 2; 3 | 56; 57 | 4; 3 |
| 9 | 4; 4 | 263; 261 | 0; 1 | 59; 60 | 1; 0 | 95; 92 | 0; 4 | 55; 56 | 4; 2 |
| 10 | 4; 4 | 196; 264 | 1; 0 | 45; 60 | 0; 0 | 67; 93 | 4; 2 | 44; 58 | 1; 2 |
| 11 | 3; 4 | 221; 243 | 5; 4 | 50; 50 | 3;2 | 81; 77 | 3; 4 | 52; 50 | 5; 4 |
| 12 | 4; 4 | 259; 262 | 0; 0 | 58; 60 | 1; 0 | 94; 95 | 1; 0 | 55; 58 | 4; 2 |
| 13 | 4; 4 | 256; 252 | 6; 9 | 54; 60 | 5; 0 | 91; 86 | 4; 8 | 56; 54 | 3; 6 |
| 14 | 4; 4 | 236; 224 | 22; 6 | 53; 49 | 4; 2 | 91; 67 | 3; 16 | 58; 28 | 2; 19 |
| 15 | 4; 4 | 231; 217 | 21; 18 | 53; 50 | 5; 3 | 67; 72 | 20; 14 | 35; 41 | 22; 12 |
| 16 | 4; 4 | 255; 226 | 4; 9 | 60; 54 | 0; 0 | 94; 82 | 1; 5 | 58; 50 | 1; 2 |
| 17 | 4; 4 | 260; 254 | 0; 1 | 59; 57 | 0; 0 | 94; 93 | 0; 0 | 60; 55 | 0; 0 |
| 18 | 4; 4 | 261; 255 | 0; 0 | 60; 56 | 0; 0 | 86; 92 | 8; 1 | 54; 56 | 6; 1 |
| 19 | 4; 4 | 256; 264 | 6; 0 | 57; 60 | 3; 0 | 92; 94 | 4; 2 | 51; 58 | 8; 1 |
| 20 | 4; 4 | 201; 178 | 6; 13 | 44; 46 | 3; 1 | 62; 62 | 13; 12 | 36; 42 | 5; 6 |
| *M* | 3.8; 3.85 | 229.6; 235.40 | 5.95; 4.50 | 52.10; 53.45 | 1.60; 0.65 | 81.05; 82.40 | 4.30; 5.15 | 49.85; 50.00 | 5.00; 4.45 |
| *SD* | 0.52; 0.49 | 37.31; 40.74 | 6.74; 5.02 | 9.02; 9.24 | 1.85; 0.99 | 14.54; 14.98 | 5.54; 4.78 | 10.03; 10.20 | 5.39; 4.78 |

### Shifted-Wald model comparisons

In a first step, we compared different model parametrizations to identify which mechanisms underlying reaction times were affected by cue-target congruency. This was done so that between group inference would be based on the best fitting model. In order to not unnecessarily expend model space, we considered only four different models. The first model (***Null Model***) assumed no effect of the congruency in the trial. Therefore, it only had three free hyperparameters. The non-decision time (*ndt*), that is thought to encompass the time not allocated to evidence accumulation such as stimulus encoding and execution of motor responses. The boundary separation (*α*), which determines how much evidence has to be accumulated for the response to be given. And finally, the drift rate (*γ*) which corresponds to the average rate at which evidence is accumulating upwards towards the response threshold. In the second model considered (***Bound Model***), the boundary separations were allowed to vary over the levels of congruency, meaning this model did not consider a pooled boundary, but two separate boundaries depending on the congruency in the trial *α_congruent_* and *α_incongruent_*. Similarly, the third model considered (***Drift Model***), allowed the drift rate to vary over the levels of congruency, meaning two drift rates were estimated: *γ_congruent_* and *γ_incongruent_*. Finally, in the last model (***Full Model***), both the drift rate and the boundary separation was allowed to vary over the level of congruency in the trial for a total of 5 free hyperparameters.

We compared models through approximated Bayesian leave-one-subject-out-cross-validation with functions of the *loo* R software package (Vehtari et al., 2017). To this end, we compared models based on the difference in expected log pointwise predictive density (ΔELPD) from the best fitting model. To quantify how much better the best fitting model is in comparison to the other ones, we used a heuristic *σ*; the ratio of the ΔELPD to its standard error (SE). Models were first independently fitted and compared to the Beta DBS and DBS-OFF data.

**S2 Table.**
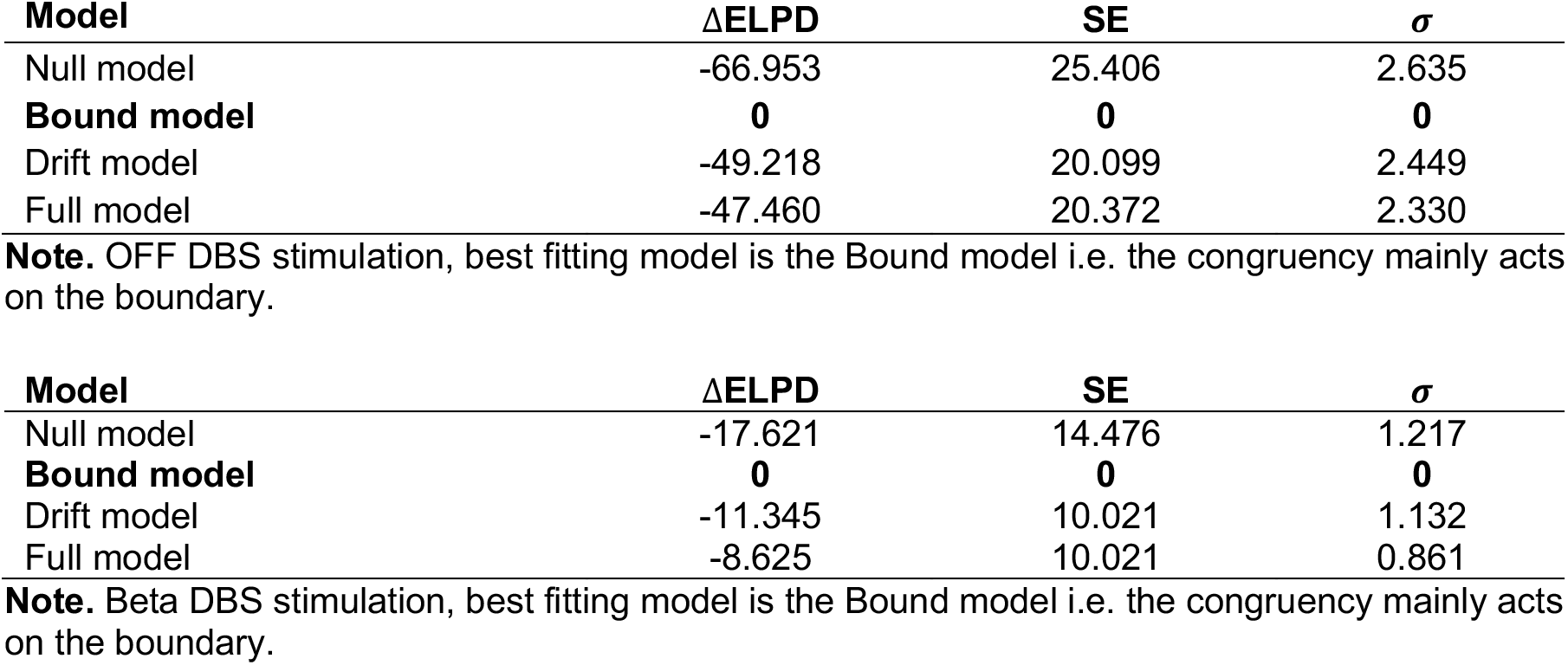
Shifted-Wald model comparisons across DBS conditions.

| **Model** | Δ**ELPD** | **SE** | ***σ*** |
|---|---|---|---|
| Null model | -66.953 | 25.406 | 2.635 |
| **Bound model** | **0** | **0** | **0** |
| Drift model | -49.218 | 20.099 | 2.449 |
| Full model | -47.460 | 20.372 | 2.330 |
| **Model** | Δ**ELPD** | **SE** | ***σ*** |
| Null model | -17.621 | 14.476 | 1.217 |
| **Bound model** | **0** | **0** | **0** |
| Drift model | -11.345 | 10.021 | 1.132 |
| Full model | -8.625 | 10.021 | 0.861 |

**Note.** OFF DBS stimulation, best fitting model is the Bound model i.e. the congruency mainly acts on the boundary.
**Note.** Beta DBS stimulation, best fitting model is the Bound model i.e. the congruency mainly acts on the boundary.

### Group-average EMG envelopes during Go trials

To visualize the temporal relationship between muscle activation and task events, we computed group-average EMG envelopes for correct Go trials separately for DBS OFF and beta DBS. EMG activity was aligned to target onset and is shown separately for congruent and incongruent Go trials. Across conditions, the group-average waveforms suggest a slightly earlier EMG response onset during beta DBS, whereas the interval from EMG response onset to button press was prolonged (see S1 Figure).

**S1 Figure.**
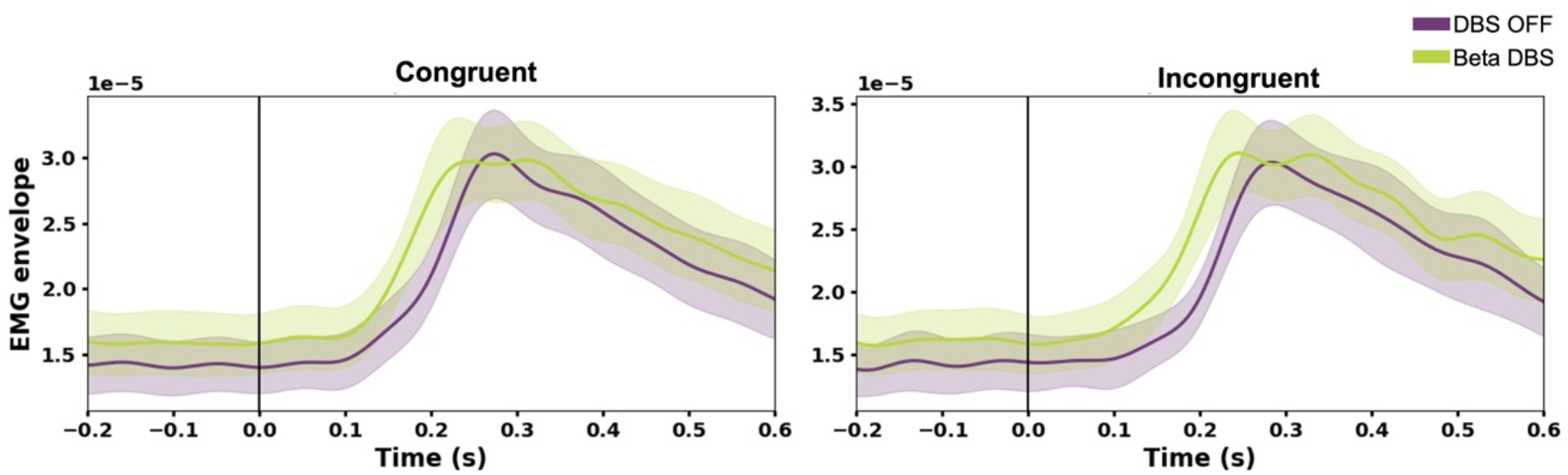
Group-average EMG envelopes during correct Go trials. Data are shown separately for congruent and incongruent Go trials. Purple traces indicate DBS OFF and green traces indicate beta DBS. Shaded areas represent the standard error of the mean. The black vertical line indicates target onset (time point 0). Movement execution time (MET) was calculated on a single-trial basis as the interval between EMG response onset and the subsequent button press.

### Association between DBS-induced behavioral slowing and error reduction

To further examine the relationship between DBS-induced changes in reaction time and error rates, we correlated changes in mean reaction time with changes in commission and omission error rates, separately for congruent and incongruent trials. A negative association between reaction time changes and commission error rates in incongruent trials approached statistical significance (Spearman’s ρ = −0.43, *p* = .058), whereas no significant correlations were found in the other conditions (all *p* > .302, S2 Figure).

**S2 Figure.**
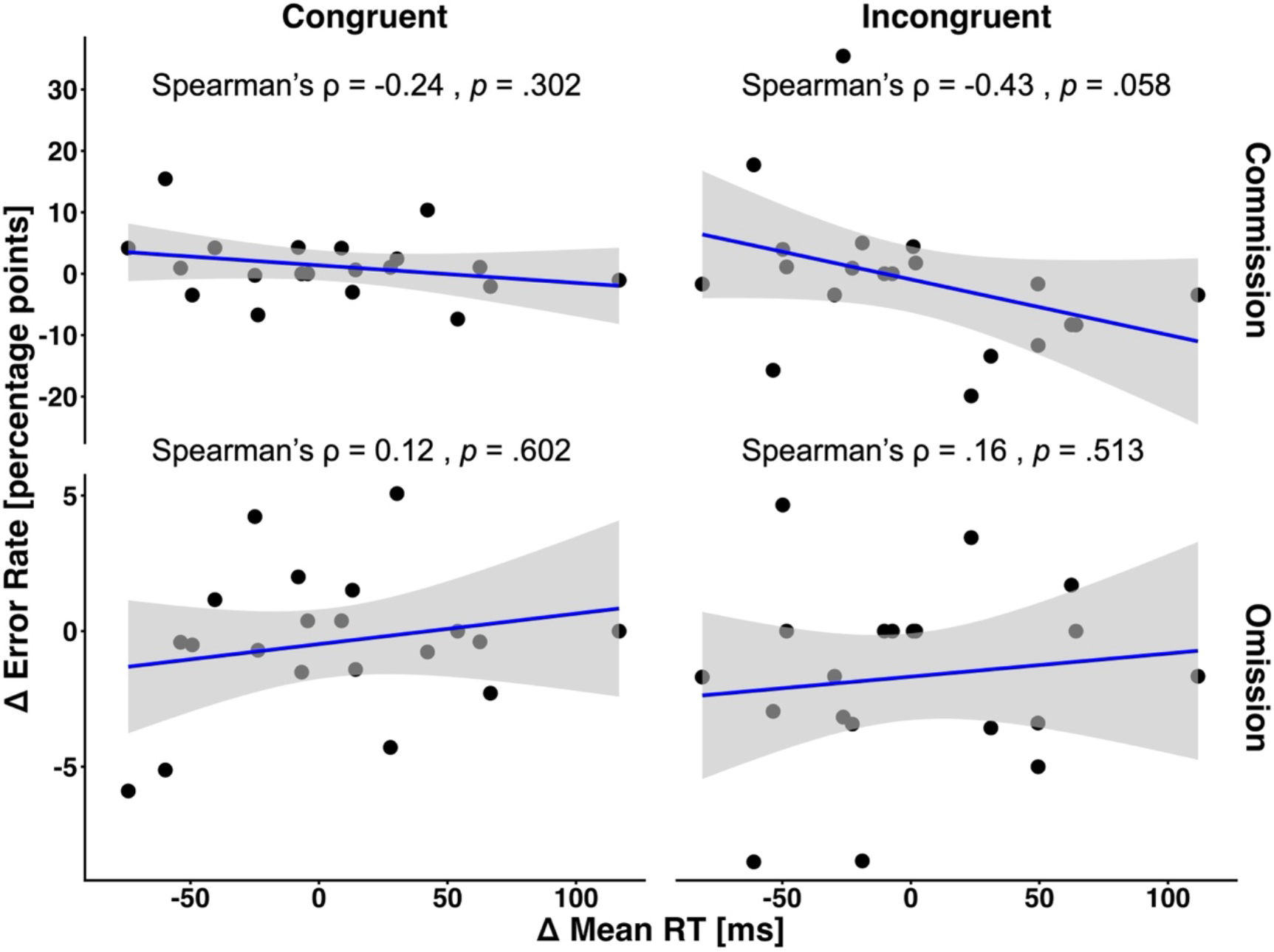
DBS-induced changes in reaction time and error rates across task conditions. Correlations are shown separately for congruent and incongruent trials and for commission (upper panels) and omission errors (lower panels). Changes in mean reaction time (Δ Mean RT) and error rates (Δ Error Rate) were calculated as beta DBS minus DBS OFF. Positive values on the x-axis indicate slower reaction times during beta DBS, whereas positive values on the y-axis indicate higher error rates during beta DBS. Each dot represents one patient. Blue lines indicate linear regression fits, and shaded areas represent the corresponding 95% confidence intervals. Spearman’s correlation coefficients (ρ) and corresponding p-values are indicated in each panel.

### Task-related source localization of beta suppression and rebound

To localize the cortical generators underlying the sensor-level beta dynamics, we reconstructed the sources of beta suppression and rebound during correct Go and NoGo trials. During correct Go trials, beta suppression following target presentation localized predominantly to the left sensorimotor cortex contralateral to the responding hand (S3A Figure). The subsequent beta rebound involved both left sensorimotor and more posterior cortical regions. During correct NoGo trials, beta suppression similarly involved left sensorimotor regions (S3B Figure). The subsequent beta rebound showed a comparable spatial pattern, including both sensorimotor and posterior cortical regions. Overall, task-related beta suppression was centered on sensorimotor cortical regions, consistent with the established role of beta oscillations in motor control (Barone & Rossiter, 2021).

**S3 Figure.**
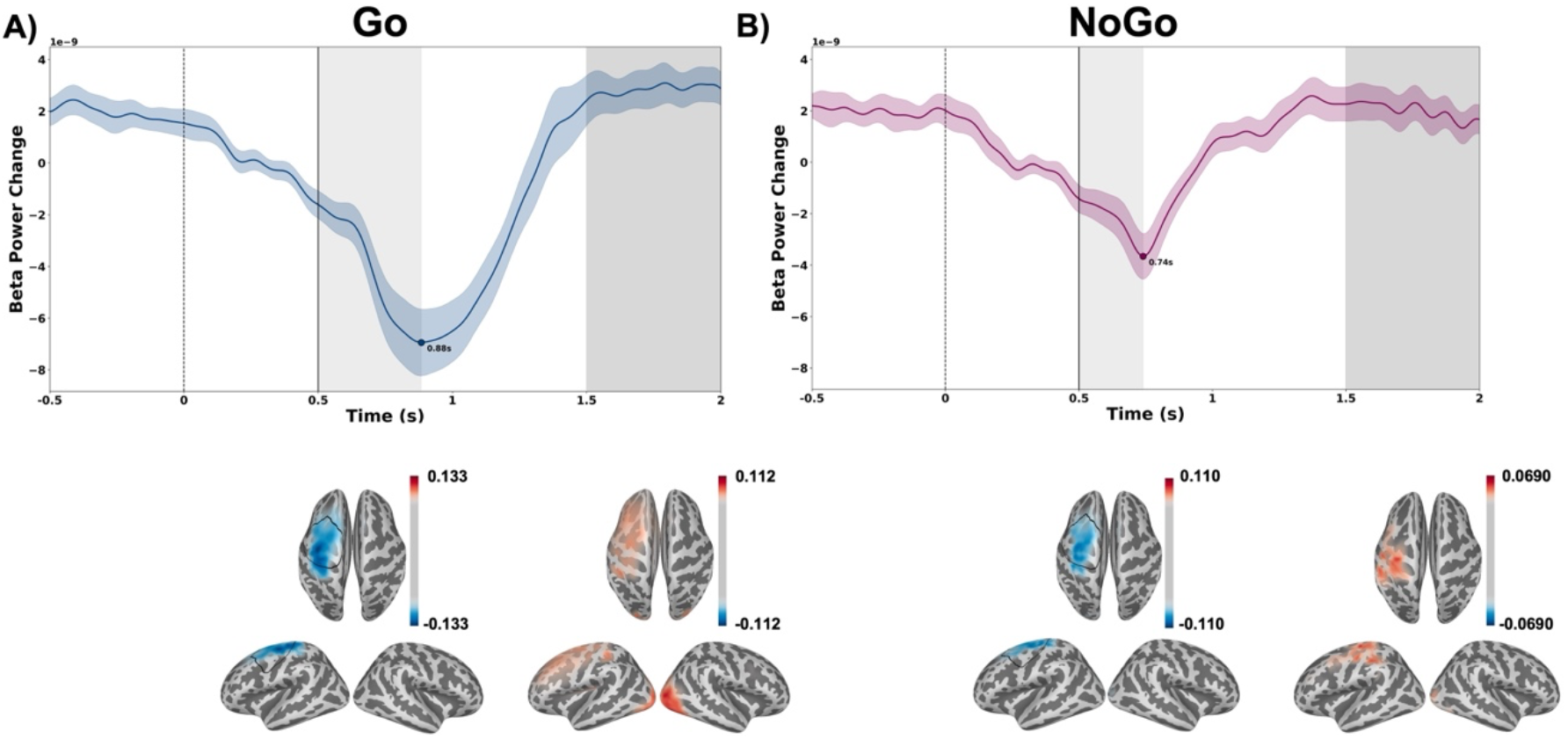
Source localization of task-related beta suppression and rebound during correct Go and NoGo trials. Data were averaged across DBS OFF and beta DBS conditions. (A) Correct Go trials (blue) and (B) correct NoGo trials (purple). Upper panels show group-average beta power (13-20 Hz) in the functional sensorimotor region of interest (ROI). Shaded intervals indicate the time windows used for source reconstruction of beta suppression (light gray, target onset to beta power trough) and rebound (dark gray, 1.5-2.0 s after cue onset). Time point 0 indicates cue onset, and 0.5 s indicates target onset. Lower panels show the corresponding source maps of beta suppression (left) and rebound (right). Source activity was quantified as the log-transformed ratio of beta power in each time window relative to the overall beta-power baseline computed across all trial types and time points.

### Effects of beta DBS on baseline and trough beta power

To characterize stimulation-related changes in beta activity further, we assessed mean beta power during the pre-movement fixation period and the beta trough, defined as the minimum beta power within the movement-related beta suppression window. Stimulation conditions (DBS OFF vs. beta DBS) were compared separately for Go and NoGo trials using paired Wilcoxon signed-rank tests implemented with the *PairedData* package (version 1.1.1). Beta power during the pre-movement fixation period was significantly higher in beta DBS than DBS OFF for both correct Go (S4D Figure; *V* = 52*, p* = .048*, rank-biserial r* = 0.50, 95% CI [0.06, 0.78]) and NoGo trials (S4C Figure; *V* = 50*, p* = .040*, rank-biserial r* = 0.52, 95% CI [0.08, 0.79]). In contrast, beta trough values did not differ between stimulation conditions in either Go or NoGo trials (all *p* > .083; S4B&D Figure). Together, these findings indicate that beta DBS was associated with elevated baseline beta levels without substantially altering the minimum beta levels reached during task-related suppression.

**S4 Figure.**
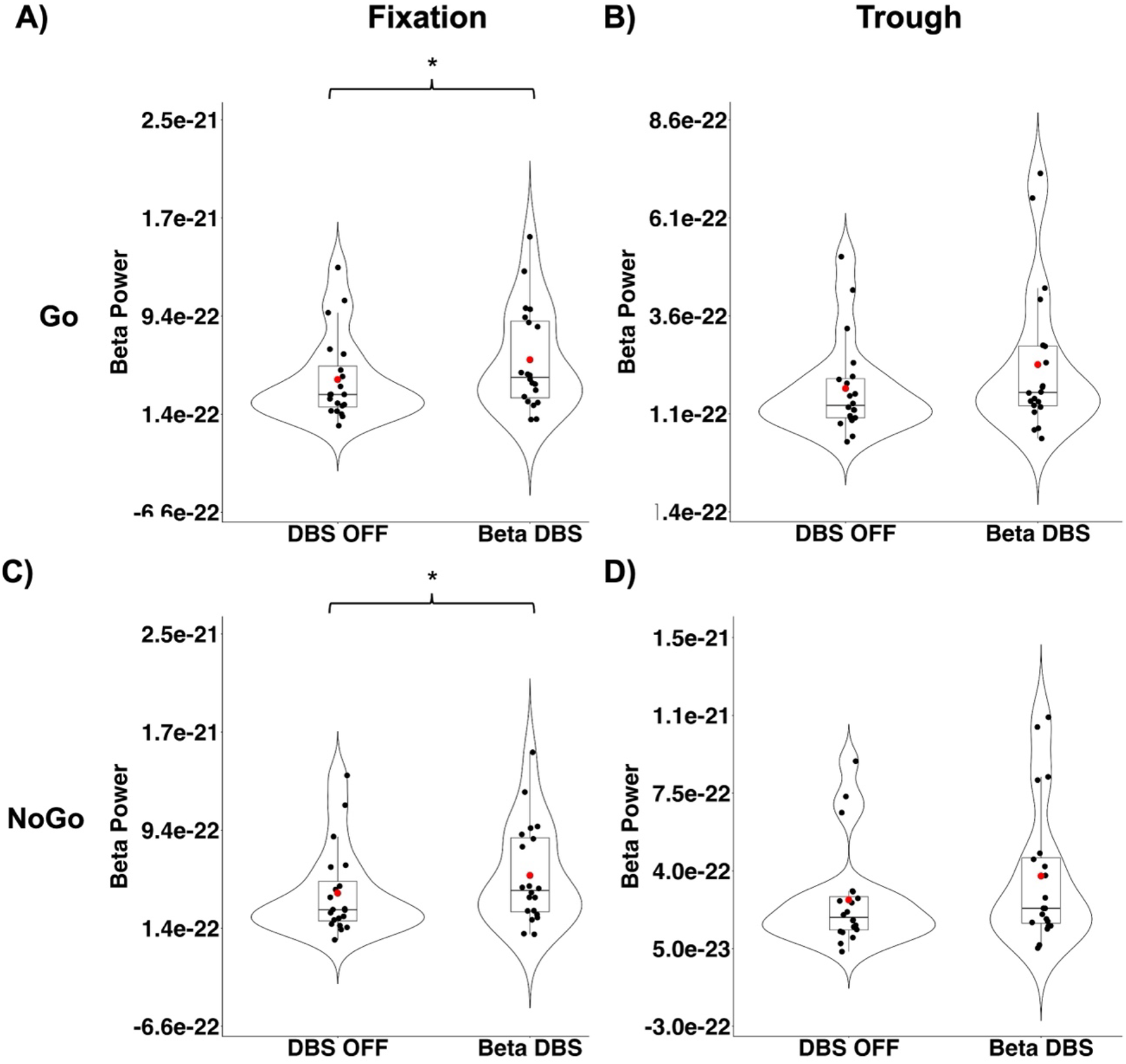
Effects of beta DBS on beta power (13-20 Hz) in the pre-movement fixation period and at the beta trough. Mean beta power during the pre-movement fixation period (−0.5 to 0 s relative to cue onset) for correct Go (A) and NoGo (C) trials. Beta trough power, defined as the minimum beta power value within the 0.5–1.5 s time window, for correct Go (B) and NoGo (D) trials. The embedded box-and-whisker plots represent the 25th and 75th percentiles of the distributions, respectively. The vertical lines indicate median values. Each dot represents one patient. The red dot indicates the group mean. * indicates *p* < .05.

## Acknowledgments

The authors thank all patients for their participation and cooperation. Furthermore, the authors thank Dafina Sylaj and Julia Gelenar Marae for testing the DBS settings for all patients before each recording and Jule Körner for helping with electrode localization.

